# Genetic Gravity: Extracting the Direction of Gene Flow from Population Graphs

**DOI:** 10.64898/2026.11.28.769910

**Authors:** Rodney J. Dyer

## Abstract

Winds, currents, river networks, source–sink gradients, and range expansions all bias the direction of gene flow, yet most summaries of genetic connectivity are symmetric. Here I introduce an extension of Population Graphs, genetic gravity, that reads direction from conditional covariance without requiring underlying demographic models or equilibrium assumptions. Edges are evaluated based on the importance of connected population neighborhoods, and resulting asymmetries are summarized as population-level genetic source–sink scores. I present two asymmetry tests: a comparison of directional and symmetric isolation by graph distance, and a gradient test for evaluating *a priori* hypotheses. Individual-based simulations revealed nominal false-positive rates for the gradient test (2.1–3.5% at α = 0.05) across a 20-fold range of migration rates, and directionality of asymmetry was recovered reliably. Genetic gravity recovered the true migration network as well as or better than the structure-based divMigrate model until genetic variation collapsed. Using the Sonoran Desert bark beetle *Araptus attenuatus* as a case study, genetic gravity identified southward post-Pleistocene expansion suggested by diversity gradients that symmetric isolation by distance missed. Genetic gravity provides an analytically tractable, model-free framework for resolving directional connectivity within complex ecological networks.

## Introduction

Inferring the pattern and direction of genetic connectivity from molecular data is central to population and landscape genetics (Slatkin, 1985; Dyer, 2015). Many processes affecting connectivity in natural populations are asymmetric: prevailing winds and ocean currents, the downstream bias of river networks, gradients in habitat quality that create source–sink dynamics, and range expansions out of refugia all bias the realized direction of dispersal (Pringle et al., 2011; Paz-Vinas & Blanchet, 2015; Paz-Vinas et al., 2015; Baker & Dyer, 2011; Wogan et al., 2024). Yet the summaries most often used to describe connectivity treat it as symmetric. Structure statistics such as *F_ST_* (and its analogs) return a symmetric value for each pair of populations, *F_ST_*_(*ij*)_ = *F_ST_*_(*ji*)_, and under an island model (*F_ST_* ≈ 1/(4*N_e_m* + 1); Wright, 1931) this value reflects the combination of genetic effective size and migration rather than the direction of exchange (Whitlock & McCauley, 1999). However, similar magnitudes of structure can arise from very different histories, and a scalar, undirected summary averages over the very heterogeneity that questions about colonization, source–sink dynamics, landscape interaction, and directional dispersal seek to address.

We have tools for this category of questions. Assignment-based methods such as BayesAss infer recent, directional migration rates from multilocus genotypes (Wilson & Rannala, 2003), and coalescent and isolation-with-migration frameworks recover asymmetric long-term migration matrices using reconstructed genealogies (Beerli & Felsenstein, 2001) or site-frequency spectra of a few populations (Gutenkunst et al., 2009). If directionality results from range expansion, we may infer directionality from gradients in genetic diversity (e.g., Garrick et al., 2013), derive a directionality index from pairwise allele-frequency asymmetries (Peter & Slatkin, 2013), or construct landscape-scale effective-migration-surface maps (Petkova et al., 2016; Marcus et al., 2021). Each is powerful within its own domain, but each also carries a characteristic cost: a prespecified demographic or spatial model, an assumption of migration–drift equilibrium, genome-scale data, few populations, explicit spatial coordinates, or substantial computation. Differentiation-based estimators such as divMigrate (Sundqvist et al., 2016) are lighter, but read direction one population pair at a time. Symmetric summaries may also mislead, as directional gene flow can obscure isolation by distance, which can be interpreted as weak spatial structure with high connectivity.

Population Graphs provide an alternative perspective on spatial genetic structure (Dyer & Nason, 2004; Dyer, 2007, 2015). Using conditional genetic covariance, a Population Graph translates genetic variance into a graph-theoretic network: each edge is estimated from the joint multilocus covariance among all populations, shifting the focus from a single index to the network’s topological shape. Neutral demographic processes, including range expansion, vicariance, and isolation by distance, each leave characteristic topological features (Dyer, 2007, 2015). Population Graphs have found applications in landscape genetics (Dyer, 2015; Daniel et al., 2024), conservation planning (Vilaça et al., 2024), biogeography (Wogan et al., 2024), life-history comparisons (Reed et al., 2023), invasion biology (Baker & Dyer, 2011), and pollen-mediated gene flow (DiLeo et al., 2014). However, graph edges are also undirected and based on population covariance, which may arise from either symmetric exchange or a one-way colonization pulse.

Here, I introduce the concept of *genetic gravity*, an extension of Population Graphs that extracts directional information from their otherwise undirected topology, based only on graph topological structure. Genetic gravity uses no covariates and is read from the Population Graph alone. Edge-level asymmetry is defined on Markov dependence through a node-local Gaussian kernel. I provide two complementary statistical tests for asymmetry based on standing structure and spatial isolation. I test for false positive rates using individual-based stochastic simulations across a 20-fold range of migration rates. Parameter and topological features are also evaluated under simulations of asymmetric migration. Model performance is evaluated against divMigrate in both symmetric and asymmetric scenarios. The framework is then applied to a published case study of a Sonoran Desert bark beetle whose phylogeographic structure predicted a complex post-Pleistocene expansion process (Garrick et al., 2013). All methods are implemented in the R package gstudio.

## Methods

The framework assumes that a Population Graph has already been constructed from multilocus genotypes; its inputs are the symmetric edge weights *e_ij_* and the adjacency structure of the graph *G* = {*V*, *E*}, with notation following Dyer & Nason (2004) and Dyer (2007; Supplemental, S1, Table S1). A Population Graph is a Markov independence graph, and two of its properties matter here. First, populations joined by an edge are *conditionally dependent*, through ongoing gene flow, recent shared ancestry, or some combination thereof. Populations joined only through others (*A* ↔ *B* ↔ *C*) are *conditionally independent* given the intermediates. An edge therefore represents a direct relationship between two populations given their covariance with the entire data set (this is distinct from pairwise parameters that evaluate couplets of locales in isolation).

### The Model of Genetic Gravity

Each symmetric edge in a Population Graph is the pooled product of two conditional relationships: the contribution of population *j* to the genetic structure of *i*, and the opposite contribution of *i* to *j*. The edge weight *e_ij_* is the conditional genetic distance (cGD; Dyer et al. 2010) used to infer isolation by graph distance (Dyer, 2015; Miles et al., 2018). Focusing on each population and its retained neighbors, *N*(*i*), I define a *neighborhood weight*, *w_j_*_∣_*_i_*, as *j*’s weight in *i*’s neighborhood, following Gaussian stochastic neighbor embedding (SNE; Hinton & Roweis, 2003):

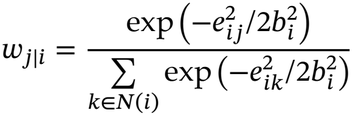

The kernel is local: populations that are conditionally independent (e.g., not directly connected) of *i* contribute nothing. The node-specific *local bandwidth b_i_* sets how quickly the kernel decays with edge distance, in the neighborhood of node *i*,

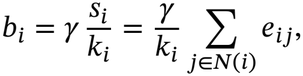

where *s_i_* is the strength (weighted degree) of population *i*, *k_i_* its degree, and *γ* a fixed multiplier: setting 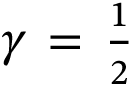 to infer the direction of gene flow, whereas *γ* = 1 describes a population’s overall weight in the network (Figure 1; Supplemental, S8).

**Figure 1.**
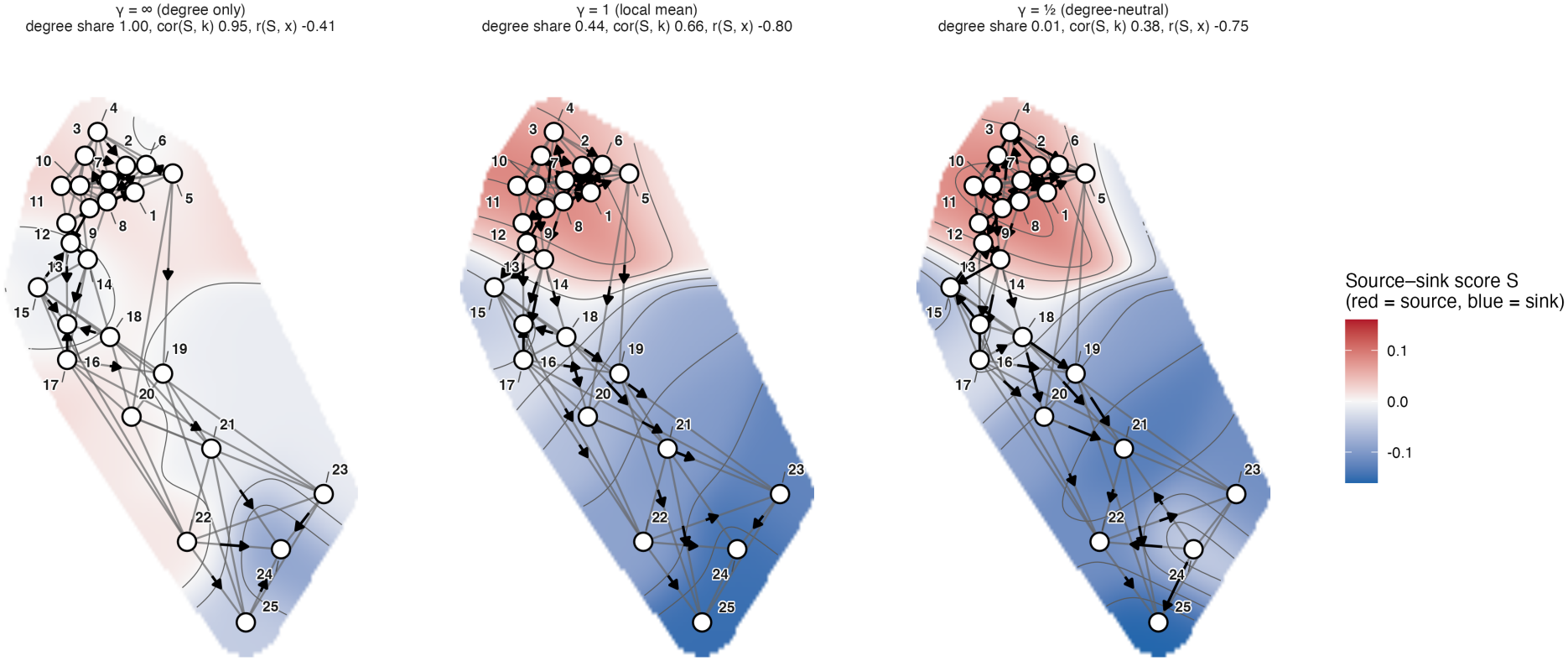
One Population Graph at three bandwidths: a *Redistributed* census on the *plateau* (lineage 73, generation 2850 of the 100-lineage run), with gene flow toward higher-numbered demes. The census was chosen as the plateau-core census closest to the plateau-core medians of *r*(*S*, *x*), Δ*R*^2^, degree share, mean |Δ*_i_*_→*j*_| and edge count (85 edges; *r*(*S*, *x*) = −0.75 against a median of −0.77). Nodes are numbered by deme and placed by a Kamada–Kawai layout (Kamada & Kawai, 1989), the same in every panel. Shading is the source–sink surface (red, source; blue, sink); arrows point from source to sink, with length proportional to |Δ*_i_*_→*j*_| (the weaker half omitted). Panel headings give the degree share, cor(*S*, *k*) and *r*(*S*, *x*) (negative: sources upstream). At *γ* = ∞, *S* is set by degree alone (cor(*S*, *k*) = 0.95) and the imposed gradient is weak (*r*(*S*, *x*) = −0.41); at the local mean (*γ* = 1) the gradient appears (*r*(*S*, *x*) = −0.80) but degree still explains 44% of the variance in Δ*_i_*_→*j*_; at the degree-neutral bandwidth 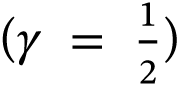 it explains 1% (*r*(*S*, *x*) = −0.75).

#### Genetic gravity

The weight of each edge is read from both ends, *w_j_*_∣_*_i_* from within *i*’s neighborhood and *w_i_*_∣_*_j_* from *j*’s. Because each node’s neighborhood size and covariate structure differ, the countervailing weights for each edge also differ. The difference in weights on an edge defines the *gravity asymmetry* for that edge,

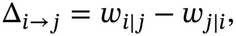

which is interpreted as node *i*’s pull on *j* minus node *j*’s pull on *i*. The asymmetry comes not from the edge itself but from the two nodes’ neighborhoods: the same *e_ij_* can be typical of *i*’s neighborhood and atypical for *j*’s. A value near zero indicates balanced exchange (symmetry); a positive value marks *i* as the genetic source and *j* as the sink (and vice versa). Under this construct, higher values point toward a *source*, and edges that share a population are not independent, so direction can now be summarized at the population level.

The *gravity* of population *i* can be defined as:

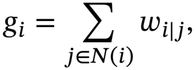

and defines the total weight population *i* holds in its neighbors’ neighborhood. Because each population’s own weights sum to one, gravity is conserved, ∑*_i_ g_i_* = *K*, and the source–sink balance *g_i_* − 1 sums to zero over the entire graph: every population that reads as a source is balanced by populations that read as sinks.

#### Source–sink scores

While gravity summarizes each population separately, the *source–sink score*, *S*, places all populations on a standardized scale. The source–sink score, *S*, assigns each population the value whose pairwise differences best reproduce the gravity asymmetries across all edges,

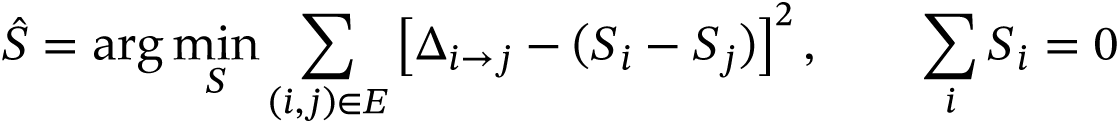 within each connected component, such that *S_i_* − *S_j_* ≈ Δ*_i_*_→*j*_. A node with a high *S* marks a source, whereas one with a low *S* represents a sink. Gravity and the source–sink scores are two views of the same quantity. Because Δ*_j_*_→*i*_ = −Δ*_i_*_→*j*_ and each population’s own neighborhood weights sum to one, the gravity balance is the *net asymmetry* over a population’s edges, *g_i_* − 1 = ∑*_j_*_∈_*_N_*_(*i*)_ Δ*_i_*_→*j*_.

In practice, the scores are estimated by least squares, solving *LŜ*= *g* − 1, where *L* is the Laplacian of the graph (Supplemental, S2.4). The score assembles these local imbalances into a single surface, much as elevations are recovered from height differences between neighboring points: populations high on this surface are those whose genetic structure has spread to their neighbors (an upstream deme, the core of a range expansion), and populations low on it are those that have received it. The scores can be displayed as a *source–sink surface* (Supplemental, S2.6), where *S* is smoothed and visualized in either graph space (e.g., Dyer & Nason, 2004; Figure 1) or in geographic space (as below). Drawing each edge as an arrow scaled by Δ*_i_*_→*j*_ gives a *gravity-field plot*.

### Directional Conditional Genetic Distance, dcGD

The same two weights also split each conditional genetic distance (cGD; Dyer et al. 2010) into directional components. The *directional conditional genetic distance* (dcGD) is *p_ij_* = *e_ij_ w_j_*_∣_*_i_*/(*w_j_*_∣_*_i_* +*w_i_*_∣_*_j_*), with *p_ji_* defined such that *p_ij_* +*p_ji_* = *e_ij_* and *p_ij_* = *p_ji_* = *e_ij_*/2 when the two weights are equal. Because dcGD is a distance, it reads opposite to the source–sink convention: conditional distance is shorter in the direction of gene flow. Using dcGD turns the undirected Population Graph into a directed, asymmetrically weighted graph over the same topology, which can be used to replace cGD in the analyses of isolation by graph distance (IBGD; Dyer & Nason, 2004), ecological resistance modeling (Dyer, 2015), and studies of range expansion (Baker & Dyer, 2011).

### Individual-based simulations

I evaluated the genetic gravity model with individual-based, forward-time simulations, following Dyer (2007). Each lineage tracks a metapopulation of *K* = 25 demes of *N* = 100 diploid individuals (census size) on a one-dimensional stepping stone model, scored at *L* = 20 independently segregating, codominant, biallelic loci with no mutation, so only migration and drift act. Starting allele frequencies were random for each locus, and generations do not overlap. Each generation, every deme produced exactly *N* offspring under a Wright–Fisher model. Selfing was strictly prevented. Deme size did not fluctuate. Migration rates are given as *m* per direction, or as *N* × *m* migrants per deme per generation.

I simulated 100 replicate lineages to assess model behavior across alternative genealogies. I imposed a 2,000-generation *burn-in* using a symmetric stepping-stone migration model (*m_i_*_→*i*+1_ = *m_i_*_←*i*+1_ = 0.025, or 2.5 migrants per deme per generation in each direction). After the *burn-in*, each lineage served as the starting lineage for an additional 2,000 generations of mating under alternative migration matrices, referred to as the *forward phase*. The forward-phase simulations evaluated how overall migration rate and connectivity asymmetry affect topological structure, differentiation, and genetic gravity. Under only symmetric migration and drift, I evaluated five migration rates spanning a 20-fold range from 5 to 0.25 migrants per deme per generation (Table 1), which also informed Type I (false positive) error rates. For asymmetric connectivity, I use the symmetric *m_i_*_→*i*+1_ = *m_i_*_←*i*+1_ = 0.025 data as the null model against which I evaluated two complementary scenarios. First, I redistributed the existing migration rate asymmetrically in a 4:1 ratio, where *m_i_*_→*i*+1_ = 0.040 and *m_i_*_←*i*+1_ = 0.010, referred to as the *Redistributed* treatment, which holds the magnitude of migration in the system constant but redistributes its direction. Next, the *Obstructed* treatment fixed the forward rate of migration (*m_i_*_→*i*+1_ = 0.025), but reduced the reverse rate by a factor of 2.5 (*m_i_*_←*i*+1_ = 0.010). This kept the forward rate equivalent to the symmetric null but reduced the overall magnitude of migration in the system.

**Table 1.** Migration rates in the forward phase (generations 2001–4000). Every branch continues the same 2,000-generation symmetric *burn-in* (*m* = 0.025 in each direction); migrants per deme per generation are *N* × *m* with *N* = 100.

| Branch | *m*<sub>*i*→*i*+1</sub> | *m*<sub>*i*←*i*+1</sub> | Migrants per deme per generation (forward / reverse) | Role |
|---|---|---|---|---|
| Symmetric | 0.050 | 0.050 | 5 / 5 | Calibration series |
| Symmetric | 0.025 | 0.025 | 2.5 / 2.5 | *Burn-in* continued; null for the asymmetric branches |
| Symmetric | 0.010 | 0.010 | 1 / 1 | Calibration series |
| Symmetric | 0.005 | 0.005 | 0.5 / 0.5 | Calibration series |
| Symmetric | 0.0025 | 0.0025 | 0.25 / 0.25 | Calibration series |
| *Redistributed* | 0.040 | 0.010 | 4 / 1 | Total rate of the null, split 4:1 |
| *Obstructed* | 0.025 | 0.010 | 2.5 / 1 | Forward rate of the null, reverse reduced 2.5-fold |

Across all simulations, I took a census every 25 generations, recording within-deme heterozygosity (*H_S_*) and among-deme structure (*G_ST_*). I constructed a Population Graph and estimated mean degree centrality (C̄*_D_*) and graph diameter (*D_G_*) for comparison to Dyer (2007). I estimated neighborhood weights, gravity asymmetries, and source–sink scores. I also applied the divMigrate model (see below) for benchmarking with existing approaches. I split the 100 replicates evenly, using lineages 1–50 as a *model development* set to evaluate degree-neutral bandwidth estimates and calibrated cutoffs for asymmetry, and lineages 51–100 for evaluation runs.

### Phases under asymmetric migration

Changing a migration matrix may initiate distinct phases in structure depending upon a lineage’s history, the distribution of genetic diversity, and the imposed scenario. I categorize the following demographic phases and evaluate model performance within each. The *ascent* begins with a change in migration and restructures among-population covariance; upstream demes receive fewer immigrants and lose heterozygosity faster. I define the end of *ascent* as the generation when the gradient in within-deme *H_e_* has completed 90% of its rise (used only to date the boundary, not for direction). Next, the *plateau* phase is defined by the period of time under stable covariance during which allele frequencies converge due to connectivity. Some lineages enter a *decay* phase where among-population variance is lost due to drift and homogenization. I set the start of *decay* as an *information horizon*, beyond which demes carry too little variation for population genetic inference, and chose a cutoff when average population polymorphism goes below 4.5 loci (many demes are fixed at this point). I use these boundaries based on standard population genetic parameters only as heuristics for separating demographic epochs within each lineage. In the summaries that follow, measurements are taken from each lineage’s *phase core* (the middle half of the interval between the boundaries of that phase). Sensitivity to phase boundaries and estimation procedures are fully discussed in Supplemental S3.2.

### Detecting Asymmetry

#### Significance testing

I explored significance testing by permuting population labels and by rewiring the graph. Label permutation was found to be anti-conservative under symmetric migration (24% of edges rejected at *α* = 0.05, rising with the difference in degree between an edge’s ends), and degree-preserving rewiring was never rejected under symmetric migration or before *decay*, responding to fragmentation as variation was lost rather than to direction (Supplemental S5.3), so I instead evaluated asymmetry using the following two approaches.

##### Source–sink gradient test

This test asks whether source–sink scores change monotonically along an axis, such as physical position along a hypothesized flow direction, using Spearman’s rank correlation, *r*(*S*, *x*); because high *S* marks a source, *r*(*S*, *x*) < 0 places the sources at low values of *x*. The null preserves the spatial structure of *S* on the census’s own Population Graph, using a Moran spectral randomization (Wagner & Dray, 2015) on the kernel-weighted adjacency with *B* = 999 randomizations, tested against a two-tailed alternative (Supplemental, S5.1). Because it reproduces the smoothness that *S* inherits from genetic drift on the graph, a rejection reflects a gradient along the covariate beyond what drift alone produces.

##### Directional isolation by graph distance (dIBGD)

This test asks whether symmetric or asymmetric covariance creates a better fit to models of isolation by graph distance (Wright, 1943). Standard IBGD regresses all-pairs cGD (shortest paths over *e_ij_*) on pairwise spatial separation |*dx_ij_*|, yielding the corrleation *R*^2^_cGD_. The directional model uses all-pairs directed shortest paths over dcGD, so that the distance from *i* to *j* may differ from that from *j* to *i*, and a hypothesized axis of flow (the stepping stone configuration) classifies each ordered pair as forward or reverse; dcGD*_ij_* ∼ |*dx_ij_*| + |*dx_ij_*| ⋅ *r_ij_*, with *r_ij_* = 1 for reverse pairs, then gives separate forward and reverse isolation slopes and a fit *R*^2^_dcGD_ adjusted for the additional slope. The improvement, 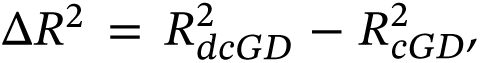 is judged against a simulated null distribution with symmetric connectivity. Where the directional model provides a better fit, the ratio of forward to reverse slopes, *b_fwd_*/*b_rev_*, describes the direction of asymmetric isolation. Because the two fits use different response matrices, the comparison is not a nested-model test, and its error rates must be characterized empirically.

##### Design-specific calibration

The sampling design affects the two tests differently. The source–sink gradient test draws its null from the study’s own graph, so its false-positive rate stays near *α* for most designs. The directional isolation comparison has no such null: the rule Δ*R*^2^ > 0 asks only whether separate forward and reverse slopes improve the fit, and in small or thinly sampled graphs they often do by chance. For a given sampling design, we can calibrate the analyses by simulating data sets under symmetric migration using the study’s own sites, sample sizes, and loci, with migration tuned to the observed level of differentiation. The 95th percentile of Δ*R*^2^ across these data sets defines the cutoff, and the fraction at or above the observed value is a one-sided *p*-value. The same data sets also give a design-matched null for the source–sink test.

The tests are interpreted as follows. If Δ*R*^2^ exceeds the calibrated cutoff, the directional model explains isolation better than symmetric migration would for that specific design, and *b_fwd_*/*b_rev_* gives the direction. If Δ*R*^2^ is below the cutoff, the improvement is no larger than symmetric migration would produce by chance, though neither case is evidence of symmetric migration. A source–sink test that does not reject is weighed against its power, which falls steeply with the number of populations. A large degree share, or a fragmented graph, means the scores largely reflect how many neighbors each population has. Comparing the observed degree share with the design-matched null distinguishes two causes: if it matches the null, thin sampling explains it; if it exceeds the null, the graph’s degree structure itself departs from symmetric exchange. Either way, the calibrated directional isolation comparison is the more reliable test. Supplemental S10 evaluates how the number of populations, the number of individuals per population and the number of loci change both tests, by rebuilding Population Graphs from subsets of the simulated data; cutoffs for each design were set on the symmetric branch of lineages 1–50 and evaluated on lineages 51–100.

#### Bandwidth

The bandwidth sets the scale at which a population’s neighbors are compared and, with it, how much of Δ*_i_*_→*j*_ reflects genetic distance versus the number of neighbors. As the kernel flattens, every weight tends to 1/*k_i_*, so the index reduces to a *topological floor*, 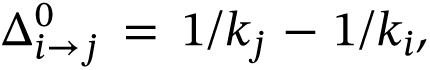 and the source–sink score to 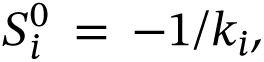 both set by degree alone. When evaluating the *direction of gene flow*, degree becomes a nuisance; when it is a population’s overall weight in the network, degree is part of the answer. Two bandwidths are therefore offered. The *degree-neutral* bandwidth, 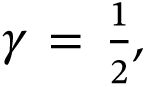 is the multiplier at which *S* carries no degree signature under symmetric migration (median 0.46 across *Symmetric* censuses in all 100 replicate lineages). It is fixed once from the symmetric null rather than tuned on each graph (Supplemental, S8.2), and it is used for both tests and for the source–sink surface. The *local mean*, *γ* = 1, keeps the contribution of degree, so that hubs read as sources and leaves as sinks; it describes a population’s weight in the network but is not suited to testing direction. With either bandwidth, the *degree share*—the *R*^2^ of Δ*_i_*_→*j*_ on 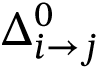 reports the impact of degree (Figure 1). Sensitivity to alternative bandwidths, including one bandwidth for the whole graph and SNE’s perplexity calibration, is assessed in Supplemental S8.1.

### Comparison with a differentiation-based method

I also scored each census with divMigrate (Sundqvist et al., 2016), which reads directional relative migration from pairwise differentiation using the *Nm* statistic of Alcalá et al. (2014). Gravity and divMigrate estimate different quantities, so the comparison was to determine how each recovers the simulated migration matrix itself. I estimated Spearman’s *ρ* between estimates from each approach and the underlying true migration model used in the simulations. A higher correlation between estimated asymmetry and the underlying migration matrix indicates a better fit. Because *ρ* also rewards an estimator for assigning tied zeros to pairs that exchange no migrants, I also scored how well each estimate separated the 48 stepping-stone links from the other 552 ordered pairs, as the area under the ROC curve (AUC; the probability that a random link outranks a random non-link, ties counted half). All seven scenarios were scored, so the comparison covers the full range of symmetric migration as well as the two asymmetric scenarios.

### Case Study: Sonoran Desert Bark Beetle

To show how the framework handles specific *a priori* directional hypotheses, I applied it to the Sonoran Desert bark beetle *Araptus attenuatus* (Curculionidae). Garrick et al. (2013) found a widespread peninsular clade whose latitudinal gradients in nuclear allelic richness indicated a complex expansion process, both northward and southward, out of a Pleistocene refugium near 27.5°N. I reanalyzed the nuclear genotypes of that clade, including 240 individuals from 27 sites. I tested each expansion on the Population Graph under the hypothesis that populations near the refugium should read as sources, those farther from it as sinks, and that genetic distance should accumulate more slowly moving away from the refugium than toward it. Distance from the refugium, *d_i_*, was measured along the peninsula’s long axis. For the directional isolation, separation was |*d_i_* − *d_j_*|; a pair was forward when *j* lies farther from the refugium than *i*, and the hypothesis predicts Δ*R*^2^ above the calibrated cutoff with *b_fwd_*/*b_rev_* < 1; standard isolation by graph distance was assessed with a Mantel test (999 permutations). I computed all quantities at the degree-neutral bandwidth (with degree share) and drew the source–sink surface in graph and geographic space. Both tests were also judged against a null calibrated for this design as described above, from 999 data sets simulated with the observed sites, sample sizes, and loci and with migration tuned to the observed differentiation (*G_ST_* = 0.14; Supplemental, S10.6).

## Results

### Detecting asymmetry

#### Symmetric migration: false positives and migration rates

Lowering the symmetric migration rate progressively structured demes (Figure 2a). At generation 3000, *G_ST_* rose from 0.19 at 5 migrants per deme per generation to 0.29, 0.45, 0.56 and 0.66 at 2.5, 1, 0.5 and 0.25. Within-deme heterozygosity fell from 0.24 to 0.11, and graph diameter grew from 10 to 34. Over the last 500 generations of the *burn-in*, the graph summaries changed little, while *G_ST_* was still rising, as expected of a stepping stone without mutation. Under genetic gravity, no symmetric branch showed a directional bias: mean Δ*_i_*_→*j*_ was zero at every rate (every 95% interval included zero), and *r*(*S*, *x*) was negative in 51–52% of censuses. At the degree-neutral bandwidth, *S* carried little degree signature (median correlation with *S*^0^ 0.10, against 0.81 at *γ* = 1).

**Figure 2.**
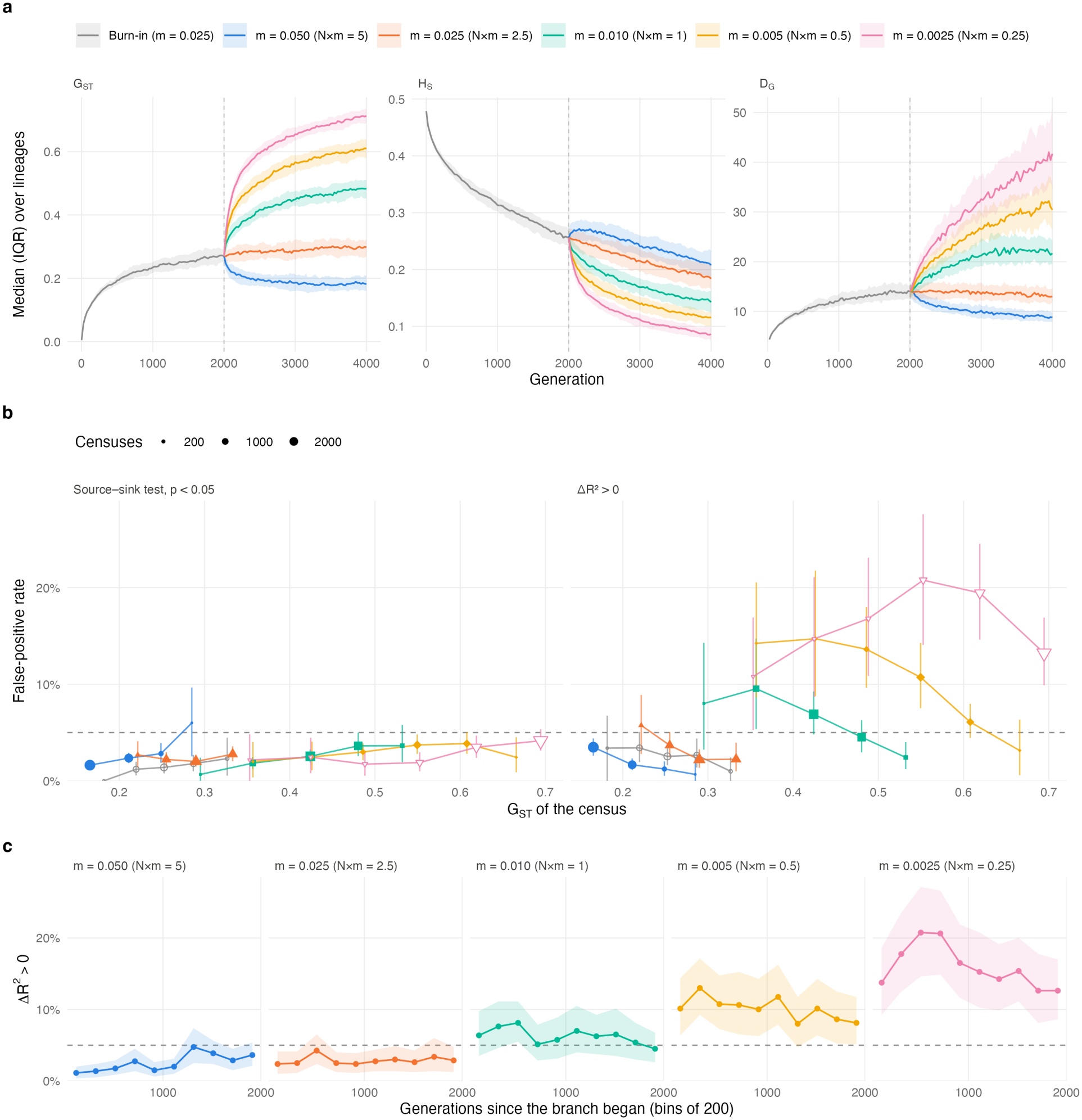
Calibration under symmetric migration, 100 lineages, degree-neutral bandwidth 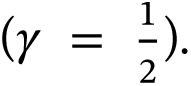 (a) *G_ST_*, *H_S_* and graph diameter *D_G_* through generations 0–4000: the shared *burn-in* (*m* = 0.025, grey) and five symmetric branches from generation 2000 (*N* × *m* = 5, 2.5, 1, 0.5 and 0.25 migrants per deme per generation); lines are medians over lineages and bands interquartile ranges, census every 25 generations. (b) False-positive rate against the *G_ST_* of the census, for the source–sink gradient test (*p* < 0.05, left) and the uncalibrated rule Δ*R*^2^ > 0 (right). Censuses with a Population Graph from the burn-in (generations 1000–2000) and the five branches (2025–4000) are binned at the deciles of *G_ST_* over all of them; each sample is plotted at its own mean *G_ST_* within a bin where it has at least 100 censuses from at least 10 lineages (118–4,250 censuses per point; point area proportional to the count). Within a branch, *G_ST_* changes with time (panel a), so position along this axis is partly time since the branch began. (c) Δ*R*^2^ > 0 by generation in the forward phase by migration rate. Vertical bars (b) and bands (c) are 95% lineage-clustered bootstrap intervals (the 100 lineages resampled with replacement, B = 10,000, the same resamples for every point)—dashed lines, 0.05. One census (m = 0.005) without a Population Graph is excluded.

##### Source–sink gradient test

The test held nominal rejection at every migration rate (Table 2). At *α* = 0.05, its false-positive rate was 1.5% in the *burn-in* and 2.1–3.5% across the five branches, rising slightly as migration fell (lineage-clustered upper limits never exceeded 4.3%). Plotted against each census’s differentiation, all five rates create a gently rising curve that stays below 5% (Figure 2b): the spectral null, built on each census’s own graph, absorbs the structure that genetic drift creates, whatever migration rate produced it.

**Table 2.** False-positive rates under symmetric migration (degree-neutral bandwidth): percent of censuses in which the source–sink gradient test rejects at *α* = 0.01, 0.05 and 0.10, and in which the uncalibrated rule Δ*R*^2^ > 0 prefers the directional model, with 95% lineage-clustered intervals (100 lineages; censuses every 25 generations; *burn-in* generations 1000–2000, branches 2025–4000; 4,100 and 8,000 censuses).

| Sample | Source–sink, *α* = 0.01 | *α* = 0.05 | *α* = 0.10 | Δ*R*<sup>2</sup> > 0 |
|---|---|---|---|---|
| *Burn-in* (*m* = 0.025) | 0.2 [0.1, 0.4] | 1.5 [1.1, 1.9] | 3.8 [3.1, 4.4] | 2.7 [1.9, 3.6] |
| *m* = 0.050 (5 migrants) | 0.4 [0.2, 0.5] | 2.1 [1.8, 2.5] | 4.8 [4.3, 5.2] | 2.6 [1.9, 3.2] |
| *m* = 0.025 (2.5) | 0.4 [0.2, 0.5] | 2.3 [2.0, 2.7] | 5.3 [4.8, 5.9] | 2.9 [2.0, 3.9] |
| *m* = 0.010 (1) | 0.5 [0.3, 0.7] | 2.8 [2.3, 3.4] | 6.3 [5.5, 7.3] | 6.3 [4.5, 8.3] |
| *m* = 0.005 (0.5) | 0.9 [0.7, 1.1] | 3.4 [2.8, 4.0] | 7.1 [6.2, 8.0] | 10.1 [7.7, 13.0] |
| *m* = 0.0025 (0.25) | 0.9 [0.6, 1.1] | 3.5 [2.7, 4.3] | 6.8 [5.5, 8.1] | 16.0 [12.6, 19.5] |

##### Directional isolation comparison

The uncalibrated rule Δ*R*^2^ > 0 was reliable at high migration though not at the lowest: it fired in 2.6% and 2.9% of censuses at 5 and 2.5 migrants per deme per generation, and in 6.3%, 10.1% and 16.0% at 1, 0.5 and 0.25 (Table 2; upper limits 8.3%, 13.0% and 19.5%). The rates did not collapse onto one curve against differentiation (Figure 2b): at equal *G_ST_*, lower migration gave more false positives. At the lowest rates, we see a rise in false-positive rates within the first 300–600 generations after migration fell, reaching about 21% at 0.25 migrants per deme per generation (Figure 2c). Among censuses with Δ*R*^2^ > 0, the slope ratio pointed downstream slightly more often than upstream (*b_fwd_*/*b_rev_* < 1 in 56–61%), so a false positive carries nominal directional bias. Neither migration rate nor *G_ST_* is known *a priori*, so real data sets should institute the comparison under a design-matched cutoff, not only when differentiation looks high.

##### Asymmetric migration: detecting direction

Both asymmetric branches passed through *ascent*, a *plateau*, and *decay*, on lineage-specific schedules (Table 3; Figure 3; Supplemental, S3.2). Under *Redistributed* migration, *ascent* ended at a median of generation 2350 (76 of 100 lineages reorganized), the *plateau* lasted 525 generations, and *decay* began at generation 2875, reached by all 100 lineages. In 54 lineages, every locus became fixed across the metapopulation before generation 4000 (generations 3275–4000), after which nothing could be measured (NA). *Obstructed* lineages moved more slowly: *ascent* ended at 2725 (69 reorganized), the *plateau* lasted 800 generations, and *decay* began at 3550 in 98 of 100 lineages, none of which fixed every locus. Measured from the switch, *Obstructed* lineages reached each boundary 1.8–2.1 times later than *Redistributed* ones, close to the two-fold difference in net bias. Directional bias homogenized the metapopulation far faster than any symmetric rate: by generation 4000, *H_S_* was 0.004 under *Redistributed* (lineages still running) and 0.034 under *Obstructed* migration, against 0.087–0.21 across the symmetric branches.

**Figure 3.**
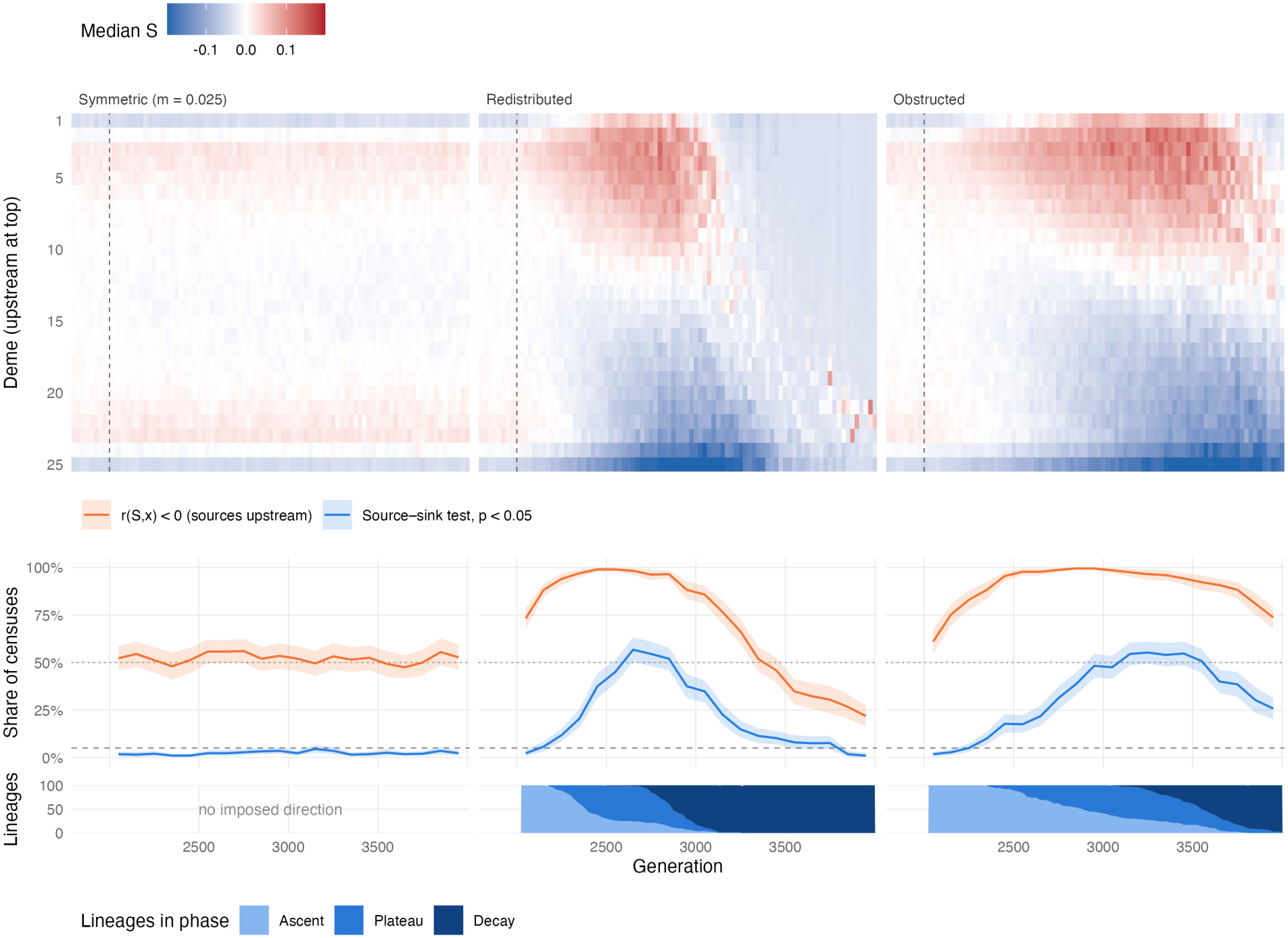
The source–sink score *S* 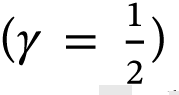 through time under symmetric (*m* = 0.025), *Redistributed* and *Obstructed* migration (columns), 100 lineages. Top: median *S* over lineages for each deme (rows; gene flow in the asymmetric branches runs toward higher deme numbers) at each census from generation 1800 (the last 200 generations of the shared *burn-in*, left of the dashed line) to 4000; red, source; blue, sink; color scale clipped at the 0.5th and 99.5th percentiles. Medians are over lineages with a graph at that census (at least 10); *Redistributed* lineages that fixed every locus drop out from generation 3275, leaving 46 at generation 4000. Under symmetric migration, the end demes (1 and 25) read as sinks and their neighbors as weak sources, a boundary effect of the stepping stone, not a direction. Middle: share of censuses in which the source–sink gradient test rejects (*p* < 0.05) and in which *r*(*S*, *x*) < 0 (sources upstream), 100-generation bins, with 95% lineage-clustered bootstrap intervals; dashed line 0.05, dotted line 0.5 (no direction). Bottom: share of lineages in *ascent*, *plateau* and *decay* (each lineage’s own boundaries; lineages that stopped with every locus fixed count as *decay*).

**Table 3.** Detection under asymmetric migration, by phase core (degree-neutral bandwidth; 100 lineages): percent of censuses in which the source–sink test rejects (*p* < 0.05) and in which *r*(*S*, *x*) < 0 (sources upstream), median *R*^2^ of standard IBGD (cGD) and of direction-aware dcGD, percent preferring dcGD (Δ*R*^2^ > 0), and, among those, percent recovering the imposed direction (*b_fwd_*/*b_rev_* < 1); 95% lineage-clustered intervals in brackets. The last row gives the range over the same lineages’ symmetric (*m* = 0.025) branch in the same windows.

| Branch | Phase | Source–sink rejects | *r*(*S*, *x*) < 0 | *R*<sup>2</sup> cGD | *R*<sup>2</sup> dcGD | dcGD preferred | Imposed direction |
|---|---|---|---|---|---|---|---|
| *Redistributed* | *ascent* | 15.3 [11.2, 19.6] | 92.5 | 0.77 | 0.69 | 34.6 [27.2, 41.4] | 100 |
| *Redistributed* | *plateau* | 55.2 [50.3, 60.3] | 99.3 | 0.64 | 0.73 | 85.6 [81.1, 89.8] | 100 |
| *Redistributed* | *decay* | 9.7 [7.8, 11.8] | 47.1 | 0.25 | 0.26 | 57.6 [53.7, 61.4] | 98.2 |
| *Obstructed* | *ascent* | 17.9 [14.4, 21.3] | 92.3 | 0.75 | 0.69 | 37.7 [31.2, 43.8] | 99.7 |
| *Obstructed* | *plateau* | 56.9 [51.8, 62.2] | 99.3 | 0.64 | 0.73 | 83.3 [79.1, 87.6] | 100 |
| *Obstructed* | *decay* | 33.5 [28.2, 39.0] | 85.8 | 0.46 | 0.54 | 72.7 [66.9, 78.1] | 100 |
| Symmetric (*m* = 0.025), paired | same win-dows | 1.9–3.1 | 48.9–53.1 | 0.81 | 0.50–0.52 | 2.2–4.2 | — |

##### Source–sink gradient test

In the phase cores, the test was rejected in 15% and 18% of *ascent* censuses (*Redistributed*, *Obstructed*), 55% and 57% on the *plateau* (about 40% with a stricter information horizon; Supplemental, S3.2), and 10% and 34% in *decay* (compared to 2–3% in the paired symmetric branch; Table 3). The direction was far more consistent than any single census could certify: on the *plateau*, *r*(*S*, *x*) was negative—sources upstream—in 99% of censuses in both scenarios (median −0.77), and in 92% during *ascent*. In *decay* the ordering held under *Obstructed* migration (86%) but not under *Redistributed* migration (47%, median 0.02), as the demes lost their variation.

In the deme-by-generation display of *S* (Figure 3, top), sources formed upstream (demes 2–10) and sinks downstream within about 250 generations of the switch. Under *Redistributed* migration, the contrast was strongest around generations 2500–2900; from about 3000 the upstream sources faded, and the medians turned neutral by about 3300, as *decay* advanced from the upstream end. Under *Obstructed* migration, the band of sources held at demes 2–9 and strengthened until about generation 3500–3800. Under symmetric migration, the end-most demes read as sinks and their neighbors as weak sources, a boundary effect of the stepping stone rather than a direction.

##### Directional isolation comparison

Standard isolation by graph distance weakened once migration became asymmetric (Figure 4, top; Table 3). The *R*^2^ of cGD on spatial separation stayed near 0.81 under symmetric migration but fell under *Redistributed* migration from 0.77 during *ascent* to 0.64 on the *plateau* and 0.25 in *decay*, and under *Obstructed* migration from 0.75 to 0.64 and 0.46. On the *plateau* the direction-aware dcGD fit exceeded it (0.73 against 0.64 in both scenarios), and the directional model was preferred in 35% and 38% of *ascent* censuses, 86% and 83% on the *plateau*, and 58% and 73% in *decay*, against 2–4% in the paired symmetric branch. Nearly every detection recovered the imposed direction (*b_fwd_*/*b_rev_* < 1 in 98–100%; medians 0.04–0.09). The test is one-sided: a preferred symmetric fit is not evidence against asymmetry, since even on the *plateau* 14% and 17% of censuses favored cGD.

**Figure 4.**
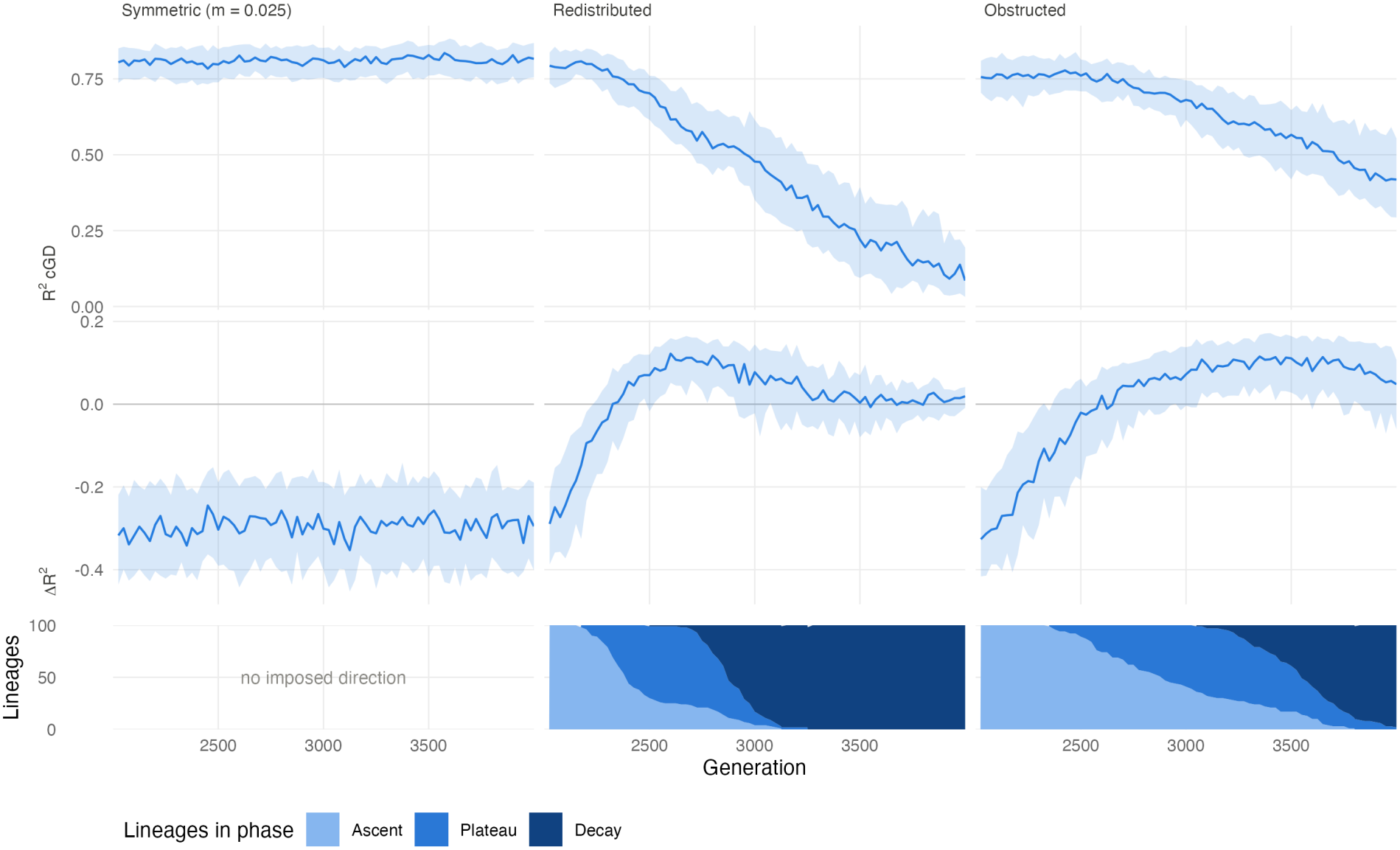
Isolation by graph distance under symmetric and directional readings of the same edges, by branch 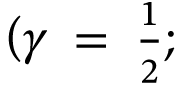; symmetric *m* = 0.025, *Redistributed*, *Obstructed*), generations 2025–4000, 100 lineages. Top: *R*^2^ of standard IBGD (cGD against spatial separation |*dx*|). Middle: Δ*R*^2^, the adjusted *R*^2^ of dcGD with separate forward and reverse slopes minus the *R*^2^ of cGD. Lines are medians over lineages at each census and bands interquartile ranges, drawn where at least 10 lineages have a value (*Redistributed* lineages that fixed every locus drop out from generation 3275). Bottom: share of lineages in each phase, as in Figure 3.

##### Design-specific calibration

The original sampling design, populations and individuals per population, determines statistical power (Supplemental, S10, Figure S4, Table S6). The power of the source–sink test fell steeply with the number of populations: with 30 individuals per population, it rejected in 71% of *Redistributed plateau* censuses with 25 populations, 35% with 15, 11% with 10 and 3% with 8. With about 10 individuals per population and 18 or more populations, its false-positive rate rose to 8–11%. The uncalibrated rule Δ*R*^2^ > 0 became anti-conservative as populations were removed (11–13% of symmetric graphs with 10 populations, 30–38% with 5). However, a cutoff calibrated for each design restored a 3–8% false-positive rate and kept more power than the source–sink test, but only when the null’s drift matched the data: a cutoff set at 2.5 migrants per deme per generation fired in up to 16% of symmetric graphs at 0.5 migrants, and one set at 0.5 migrants held both rates at the cost of about half the power with 15 or fewer populations.

#### Bandwidth

Scaling the bandwidth parameter from *γ* = 0.25 − 2.0 revealed impact of a population’s neighborhood size (its degree): under symmetric migration it explained 2–5% of the variance in 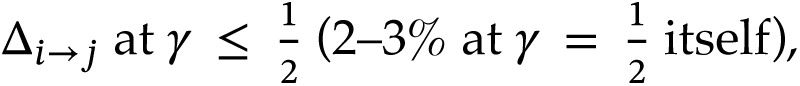 52–58% at the local mean and 94–96% at *γ* = 2 (Supplemental, S8.1, Figure S3). Both tests stayed calibrated at every finite bandwidth under symmetric migration (source–sink rejections 1–5%; Δ*R*^2^ > 0 in at most 3% of censuses at 2.5 migrants per deme per generation), and *plateau* power peaked at *γ* = 0.50 − 0.71 for both (55–59% and 82–86%), so the degree-neutral bandwidth fixed did as well as any fixed choice. Tuning the multiplier separately for each graph lowered power and found no root in about 10% of symmetric graphs and 44% of *Redistributed* graphs in *decay*; kernels that do not scale with local neighborhood density either lost power (a flat kernel: 6–11% rejections on the *plateau*) or inflated false positives (a nearest-neighbor kernel: Δ*R*^2^ > 0 in 15–18% of symmetric censuses), and a single bandwidth for the whole graph or SNE’s perplexity calibration kept the source–sink test calibrated but lost most of its power (*plateau* rejections 7% and 5%, and 22% and 18%) (Supplemental, S8.1–S8.2). Edge-level orientation was the least stable quantity: between 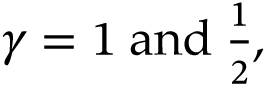, 22–28% of edges changed sign, yet the median *r*(*S*, *x*) on the *plateau* stayed between −0.60 and −0.83 at every value of *γ* from 0.35 to 1.41.

### Comparison with divMigrate

Under symmetric migration, both genetic gravity and divMigrate agreed with the true migration matrix at every rate, with genetic gravity yielding higher correlations: median *ρ* 0.52–0.56 for *w_j_*_∣_*_i_* against 0.41–0.46 for *Nm* (Figure 5). Because the symmetric truth carries no direction, this agreement measures which demes exchange migrants; both estimators oriented 50% of the stepping-stone links “forward”. divMigrate returned a usable matrix in 86–100% of censuses at generation 4000 across the symmetric rates, least often at the lowest.

**Figure 5.**
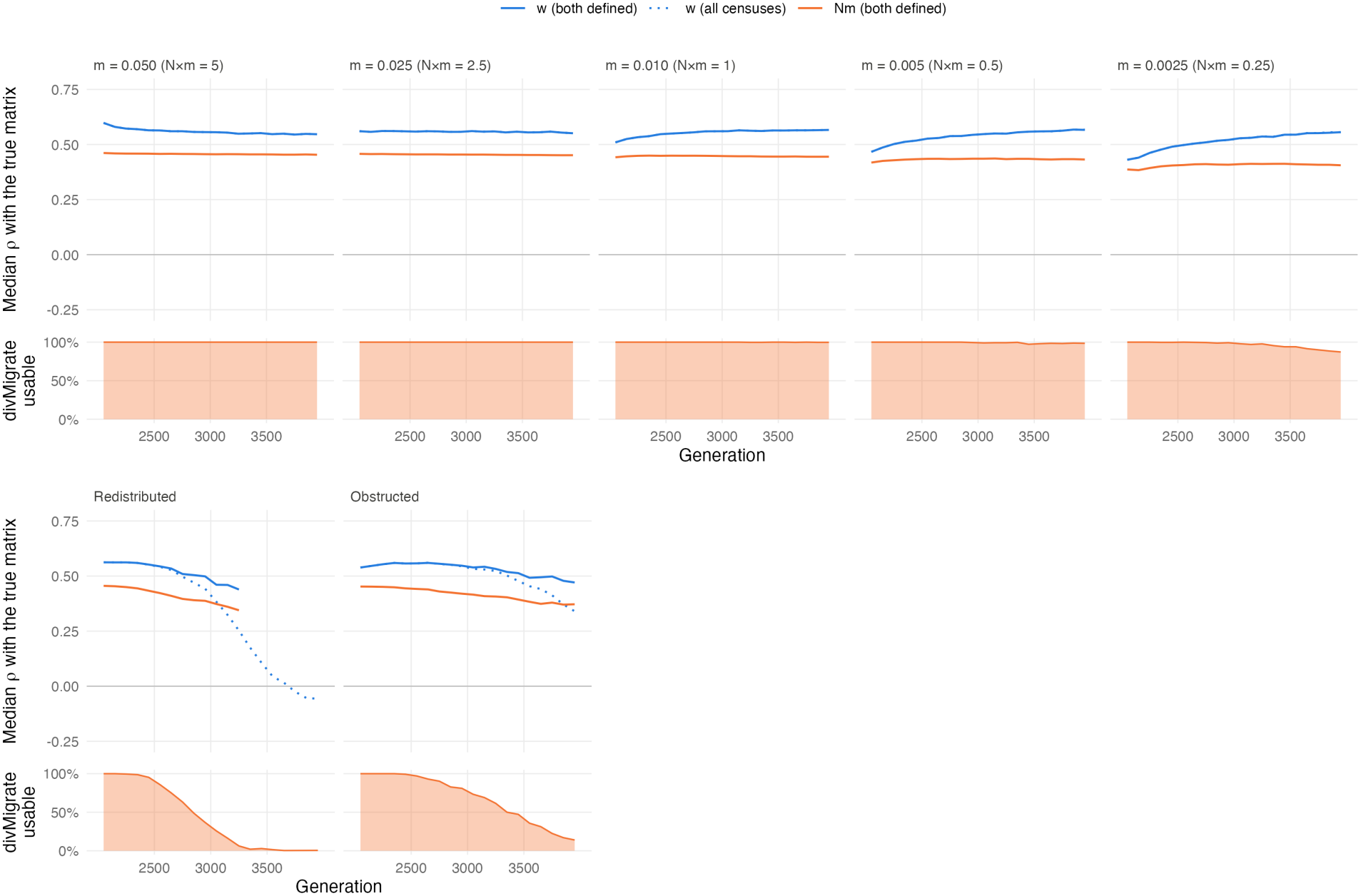
Agreement with the true migration matrix, by branch (columns; symmetric rates in the top row, asymmetric branches below). Top of each row: median Spearman’s *ρ* between each estimate and the truth over the 600 ordered deme pairs (true rates on the 48 stepping-stone links, zero elsewhere), for genetic gravity’s *w_j_*_∣_*_i_* 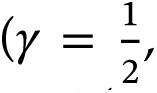, blue) and divMigrate’s relative *Nm* (orange), over censuses where both are defined (solid), and for *w_j_*_∣_*_i_* over every census with a graph (dotted; it departs from the solid line where divMigrate fails). Bottom of each row: share of censuses at which divMigrate returned a usable (finite, non-negative) matrix, the 100-generation bins, drawn where a bin has at least 20 censuses; 100 lineages.

Under asymmetric migration, *w_j_*_∣_*_i_* again agreed more closely with the true matrix in every phase (median *ρ* on the *plateau* 0.54 against 0.42 and 0.41 for *Nm*; Figure 5), but *Nm* oriented more of the stepping-stone links in the imposed direction (*plateau* 69% and 65% against 63% and 62%). Neither recovered the strength of the bias: the forward-to-reverse ratio of *Nm* was about 1.2 against true ratios of 4 and 2.5. By AUC, the two estimators were close through the *plateau* (0.96 and 0.96 for *w_j_*_∣_*_i_*, 0.94 and 0.94 for *Nm*). Both lost agreement as variation disappeared (median *ρ* in *decay* 0.38 and 0.46 for *w_j_*_∣_*_i_*, 0.31 and 0.36 for *Nm*), and divMigrate failed first: it returned a usable matrix in 82% and 70% of *plateau* censuses and 3% and 15% in *decay*, whereas a Population Graph could be built at every census until the metapopulation became fixed. In the few decay censuses where *Nm* could be estimated, 20 *Redistributed* and 39 *Restricted* lineages, it ranked the links slightly better than *w_j_*_∣_*_i_* (median AUC 0.83 and 0.88 against 0.78 and 0.85), as the graph dropped edges that were true links; across every decay census with a graph, the AUC of *w_j_*_∣_*_i_* was 0.59 and 0.79.

Part of this difference for both the symmetric and asymmetric cases is due to sparsity. Both estimators separated demes that exchange migrants from those that do not almost perfectly (median AUC 0.97–0.99 for *w_j_*_∣_*_i_* and 0.93–0.99 for *Nm*), so the difference in *ρ* largely reflects sparsity. A Population Graph assigns zero weight to pairs without an edge, as they are conditionally independent based on genetic covariance among all populations. Conversely, divMigrate assigns a value to every pair of populations, even those that are not directly exchanging migrants, based on similarity in allele frequency spectra under a designated migration model.

### Case Study: Sonoran Desert Bark Beetle

The Population Graph had 34 edges among the 27 sites and four components that recapitulate the regional populations of Garrick et al. (2013; Figure 6): fourteen central sites (24.7–27.4°N), nine northern sites (27.5–29.3°N), and two southern dyads, which carry no directional information and were not considered further. The central and northern components meet at the hypothesized refugium, so the graph’s own partition places the divide where Garrick et al. (2013) located the refugium, consistent with divergent expansion from a common refugium.

**Figure 6.**
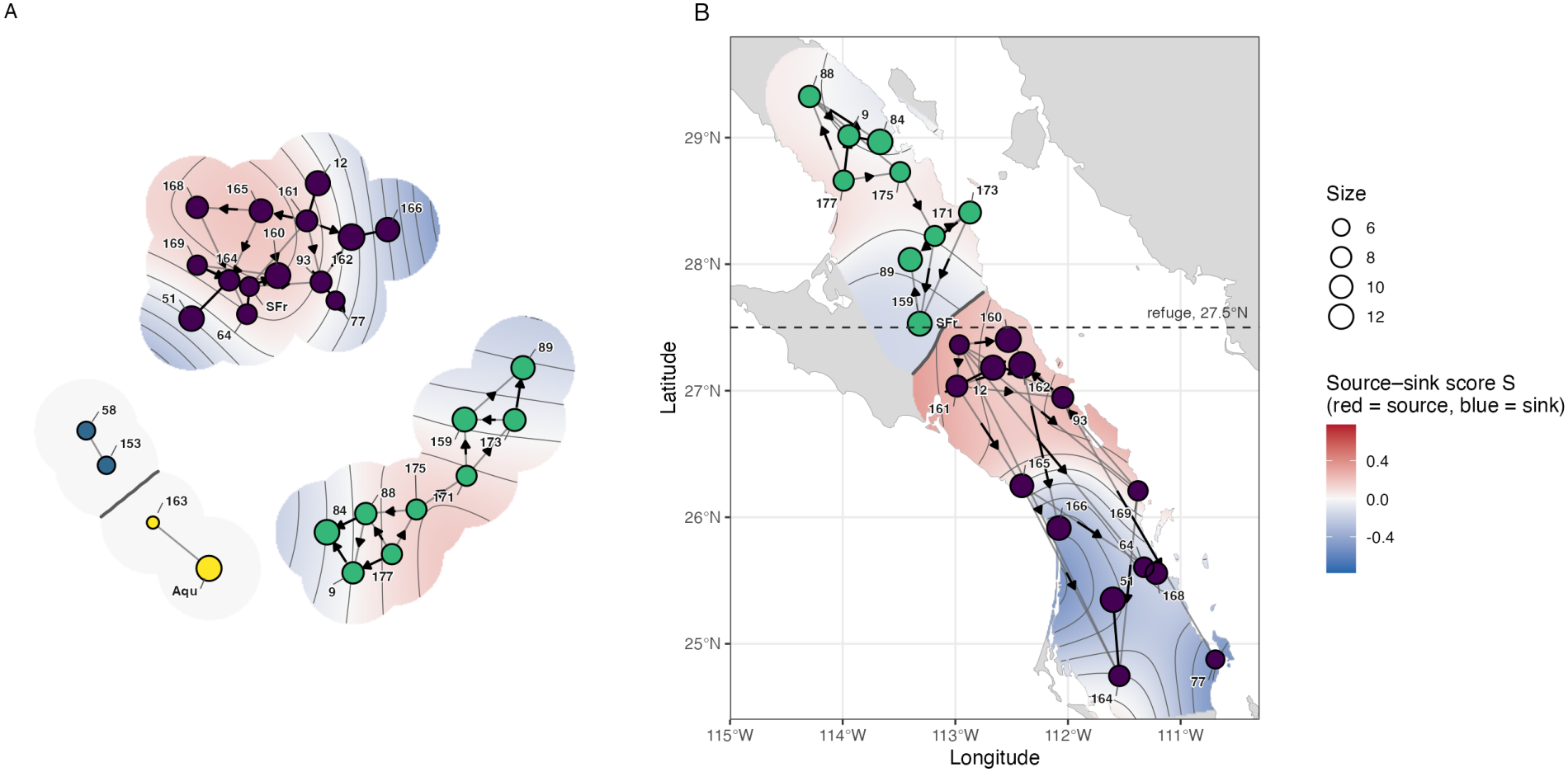
Source–sink surfaces for the peninsular clade of *Araptus attenuatus* at the degree-neutral bandwidth, (A) in graph space (Kamada–Kawai layout) and (B) in geographic space. Nodes are colored by connected component: 1, central (14 sites; tested for southward expansion); 3, northern (9 sites; northward); 2 and 4, two-site components whose scores are zero by symmetry (shown in A only). The dashed line marks the hypothesized refugium (27.5°N; Garrick et al., 2013), and node size is within-population genetic variability. Red, source; blue, sink; because *S* sums to zero within each component, colors are comparable only within a component. In B, the grey line marks where the surfaces of components 1 and 3 meet. Arrows point from source to sink, with length proportional to |Δ*_i_*_→*j*_|.

*Southward expansion (central component).* Isolation by graph distance was absent under the symmetric model (R^2^_cGD_=0.007, Mantel *p* = 0.23, 91 pairs) but present under the directional one (R^2^_dcGD_ =0.20; Δ*R*^2^ = 0.20). Against a calibrated null, the improvement was significant (one-sided *p* = 0.005); without calibration, Δ*R*^2^ > 0 arose in 34% of symmetric null data sets. Conditional genetic distance accumulated moving north, toward the refuge (reverse slope 7.4 × 10^−3^ per km), but not moving south, away from it (forward slope −4.6 × 10^−3^ per km), the exact pattern expected of a southward expansion. The strongest sources were the sites nearest the refuge (161, SFr and 93; 27.0–27.4°N) and the strongest sinks lay farther south (166, 51 and 77; 24.9–25.9°N), but the gradient test did not reject (*r*(*S*, *d*) = −0.55, *p* = 0.44; design-matched null *p* = 0.15). The reason is the shape of the component: its graph is nearly a star centered on the refuge sites, with the sinks as single-edge leaves, so the scores largely restate which sites are hubs (degree share 0.85). Symmetric exchange rarely produced such a star for this design, even when the null reproduced the observed decline in diversity away from the refuge. These conclusions held across bandwidths, locus subsets, and alternative null models (Supplemental, S10.6–S10.9). The data suggest that the central component retains the directional signature of a southward expansion from the refuge, detected by the calibrated directional isolation comparison and consistent with the source–sink scores.

*Northward expansion (northern component).* Isolation by graph distance was strong under the symmetric model (R^2^_cGD_=0.37, Mantel *p* = 0.002, 36 pairs), yet separate forward and reverse slopes did not improve on it (Δ*R*^2^ = −0.11; slope ratio 0.89; calibrated *p* = 0.96). The source–sink scores also showed no gradient in this direction (*r*(*S*, *d*) = 0.10, *p* = 0.80), and the degree share (0.36) was typical of the design. With nine sites, however, simulated null distributions for both tests showed little statistical power to differentiate (Supplemental, S10.2, S10.8). The data suggest that the northern component shows isolation by distance consistent with ongoing exchange, but no detectable asymmetry from post-Pleistocene range expansion, an absence that nine sites can establish only weakly.

## Discussion

Genetic gravity converts the conditional topology of a Population Graph into a signed field of directional influence, using only the edge weights the graph already contains and without a demographic model or an equilibrium assumption. Each undirected edge pools two neighborhood relationships—how typical the edge is from the perspective of each of the two populations it joins—and the difference between them, the gravity asymmetry Δ*_i_*_→*j*_, is summarized at the population level by the source–sink score *S*. Two tests ask whether that ordering has a direction: a gradient test along a population-level covariate, and a directional isolation comparison that carries the same information into isolation-by-distance and resistance analyses through dcGD. The framework measures the relative influence of populations on standing conditional genetic structure. It is not a migration rate *per se*, and a genetic sink is distinct from an ecological demographic sink sensu Pulliam (1988). Rather than substituting for parametric migration models, genetic gravity defines the underlying topological asymmetry on which explicit demographic and ecological hypotheses can be formulated.

Among the directional methods reviewed, genetic gravity sits at the low end of assumption load: it needs no demographic model or equilibrium, requires spatial information only when testing a hypothesis about the axis of flow, works from a single snapshot, and requires only a sparse least-squares solve. It also works with small marker panels (eight loci in the case study, twenty in the simulations), far too few for site-frequency-spectrum methods (e.g., Gutenkunst et al., 2009), so it can read a directional signal from data sets already in hand, albeit with less power. The price is that it describes covariate structure rather than estimating microevolutionary rates. However, it adds the ability to separate processes that symmetric summaries conflate. Pairwise differentiation, or weak isolation by distance, can arise from stable symmetric exchange or from directional gene flow, and in both simulations and the case study, the symmetric description understated structure that the directional description recovered. The comparison with divMigrate shows what that trade means in practice. *Nm* oriented individual adjacent links in the imposed direction somewhat more often than *w_j_*_∣_*_i_*, whereas *w_j_*_∣_*_i_* separated the actual corridors slightly more cleanly until *decay*, and *Nm* could no longer be estimated well before the Population Graph lost its structure; neither recovered the strength of the bias. The underlying difference is network conditioning. A pairwise estimator evaluates each pair of populations in isolation, so gene flow from *A* to *C* routed through *B* registers as direct exchange between *A* and *C* in *Nm*.

In contrast, the Population Graph’s conditional independence reveals *A* ↔ *B* ↔ *C* connectivity without *A* ↔ *C* direct connections (Supplemental, S9.2). The clearest result is a separation by scale of inference: the genetic gravity framework is robust at the population level and fragile at the individual edge level. Population Graphs, and by extension the genetic gravity framework introduced here, emphasize the full topology over the constructed components and aim to provide a graph-theoretic construct well suited for subsequent downstream analyses (Dyer & Nason, 2004; Baker & Dyer, 2011; DiLeo et al., 2014; Dyer, 2015).

Because graph permutation approaches inflate false positive rates, I developed significance testing for asymmetry as a whole-graph approach rather than an edge-by-edge evaluation. The source–sink and directional isolation tests provide complementary inferences (Table 4), calibrated, respectively, on the graph itself and on simulations matched to the design, differentiating localized and global patterns of asymmetry.

**Table 4.**
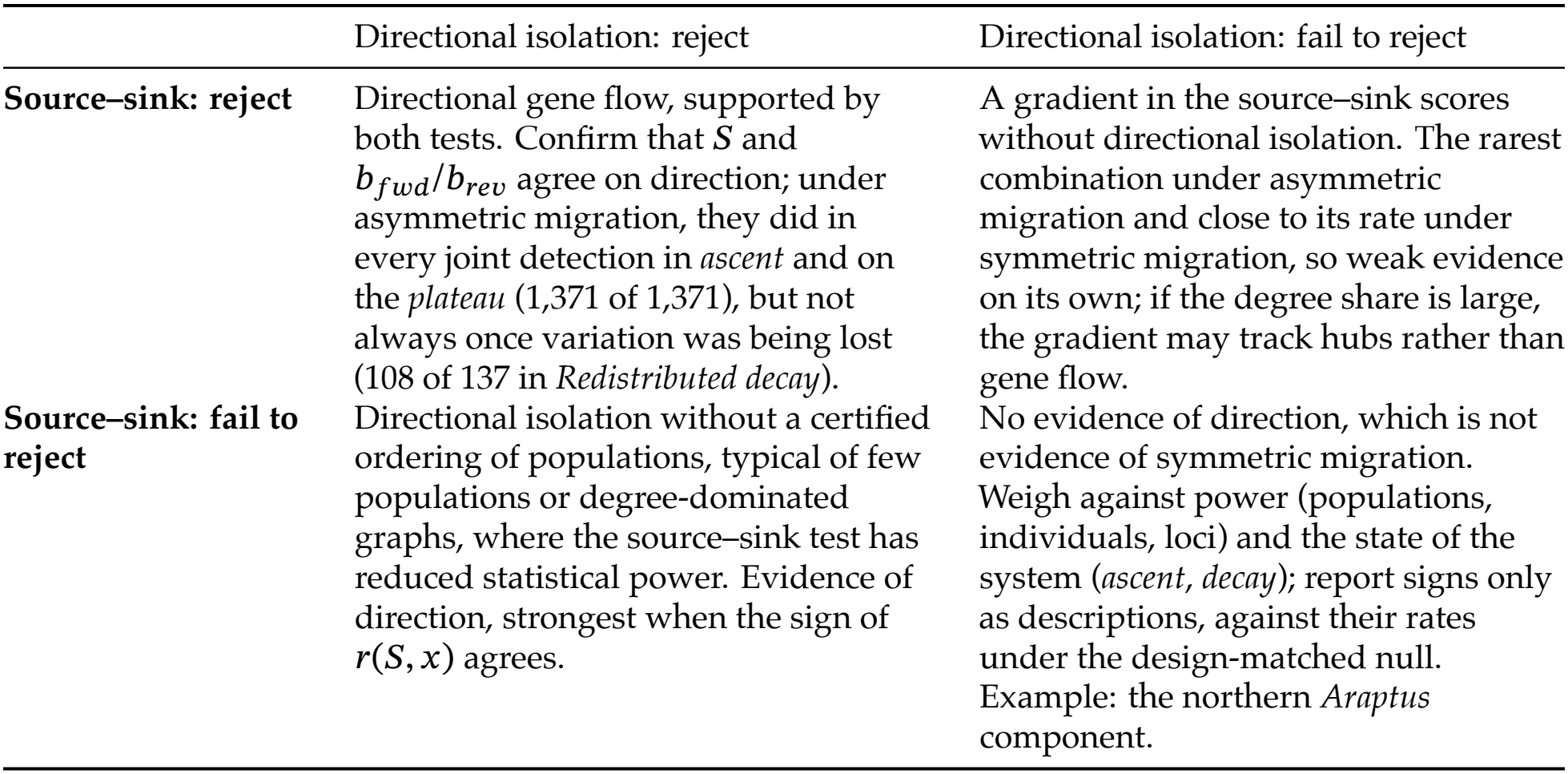
Inference grid for simultaneous source–sink gradient (rows) and directional isolation by graph distance (columns) tests.

The two tests differ most in how they behave when no direction can be detected. The source–sink test held its rate from 5 to 0.25 migrants per deme per generation, because its null is drawn from the census’s own graph. The uncalibrated directional isolation rule did not: it fired more often as migration fell to 16% at 0.25 migrants per deme per generation, more so in the few hundred generations after migration dropped, and differentiation alone did not predict when. A study cannot observe either quantity, and recent loss of connectivity, the case landscape genetics is often asked about, is when the rule is least reliable. The directional isolation comparison should therefore always be judged against a design-matched cutoff, and a directional fit without a source–sink rejection should be treated as weak evidence. Individual edges have no calibrated test (Supplemental, S5.3), so the direction of any one edge is less informative than patterns across all edges in the topology. Moreover, a low source–sink score is not by itself evidence of immigration: an isolated population can also read as a sink, so *S* is best interpreted alongside within-population diversity and node degree. Some limits apply to every method that seeks to estimate gene flow from standing variation. When diversity is very low, differentiation reflects the product *N_e_m* (*F_ST_* ≈ 1/(4*N_e_m* + 1)) rather than the direction of exchange, and once among-population variance is exhausted, neither the presence nor the direction of migration can be statistically recovered through structure-based approaches (Supplemental, S12). Pairwise statistics reach that limit one pair of populations at a time; a Population Graph, estimated jointly, reaches it later but still does.

The source–sink scores show a system’s state and direction. However, the steepness of the source–sink gradient *should not* be interpreted as a measure of the strength of asymmetry—it is scale-free. In the simulations, the *Obstructed* and *Redistributed* lineages produced nearly the same *plateau* gradient despite a two-fold difference in net migration rate bias. The net bias affects how soon a lineage reaches its *plateau*, not how strong the signal is once there. The directional isolation by graph distance (dIBGD) test complements the source–sink score by translating topological asymmetry into an explicit spatial model: whereas the source–sink surface maps directional potentials across unconstrained networks, dIBGD evaluates connectivity along a designated geographic or ecological axis. Under standard IBGD, distance is continuous in all directions, whereas the dIBGD test requires the researcher to test an *a priori* spatial axis. For sampling designs targeting large spatial and temporal scales, as in phylogeographic inferences, these axes are often derived from historical climate or co-occurring species patterns. However, for studies in landscape and population genetics, which aim to identify localized disruptions to connectivity and movement, the identity, location, and extent of these axes are often the study’s goal rather than a design input used in hypothesis testing. However, the eigenstructure of the source–sink surface (Figure 6B) contains directional information, though its derivation requires a much more detailed treatment than space allows in this manuscript (Dyer, in prep.).

These results have practical consequences for study design. The usual advice for population and landscape genetic analysis is to minimize the expected variance in structure parameters, roughly Φ^−1^ individuals per population (Falconer, 1981), which here would be four or five individuals. For a Population Graph, this falls below the sample size needed for stable estimates of the within-population genetic variance on which topology estimation depends, and with about ten individuals per population the source–sink test itself begins to reject too often. With sufficient within-population representation, more populations increase the power of the source–sink test, more loci increase the power of the source–sink test, and sites should be selected to cover the full length of the hypothesized flow direction or other landscape features suspected of impacting connectivity. With fewer than about ten populations, neither test could reliably establish direction (Supplemental, S11)—the benefits of adopting a graph-theoretic analysis approach are maximized with non-trivial topologies.

Repeated sampling of the same populations would turn a single set of source–sink scores into a time series and locate a system within the sequence of states described here. Ecological or directional resistance, such as river networks or prevailing winds, can replace spatial separation in both tests, and each population’s local scale could be conditioned on at-site covariates. At the same time, the multiplier stays fixed (see DiLeo et al., 2014). However, most studies are a single snapshot in time. The *Araptus* samples sit at an unknown point in a time series that began with expansion from the refugium after the Last Glacial Maximum and continues to the present. In the simulations, asymmetry was hardest to detect during *ascent* (15–18% of censuses for the source–sink test and 35–38% for the directional comparison), easiest on the *plateau* (55–57% and 83–86%), and harder again after entering a *decay* phase. At any point in that sequence, a non-significant result is therefore *not evidence* of symmetric migration. The northern *Araptus* component makes the point: Garrick et al. (2013) inferred a northward expansion there from diversity gradients, but with nine sites a graph without a directional signal cannot distinguish symmetric exchange from an expansion too weak to detect.

Most inferences about directional gene flow come from systems in which direction is expected along a single axis—expansion from a refugium, downstream drift along a river, dispersal on a prevailing wind—and the simulations and case study here are of that kind; a one-dimensional expansion along the Baja California peninsula after the Pleistocene is not, in itself, surprising. Natural landscapes rarely conform to uniform, isotropic assumptions. Propagule movement is routed through heterogeneous networks where conduit permeability varies by orders of magnitude. For example, in the western black widow, gene flow among cities forms a network of urban hubs whose connections span far greater distances than those between each city and its surrounding habitat (Miles et al., 2018): part of the dispersal network is highway and part of it back road. Not only is a test along a hypothesized spatial axis poorly matched to such systems, but as we understand more localized patterns of connectivity, it is also more likely that there ceases to be a *single axis*. The source–sink scores, by contrast, are computed without an axis or covariate, so the source–sink surface can suggest where channels of gene flow lie—canalized paths, in something like Waddington’s (1957) sense of a chreod—rather than requiring a hypothesis about them at the outset.

Classic summary statistics such as *F_ST_* (and its many derived descendants) often act as terminal endpoints of analysis that compress multidimensional genetic variance into a single, irreversible scalar—a degenerate projection in the sense that a broad constellation of evolutionary and demographic histories yields an identical value while providing no insight into its generative architecture. Conversely, a framework like Population Graphs preserves this structural fidelity. By decomposing among-strata genetic variance into an explicit network of conditional independence, the graph functions not as a numerical cul-de-sac, but as an open analytical platform upon which subsequent spatial, demographic, and ecological hypotheses can be directly formulated and tested.

## Acknowledgements

I wish to thank A. Eckert, R. Garrick, J. Nason, & B. Verrelli for input on earlier drafts of this manuscript.

## Author Contributions

R.J.D. conceived the study, developed the method and software, performed the simulations and analyses, and wrote the manuscript.

## Data Accessibility and Benefit-Sharing

### Data and software accessibility

All methods described here are implemented in the open-source R package gstudio (Dyer, 2026a; version 1.17.0; https://doi.org/10.5281/zenodo.25572437), which also incorporates the conditional genetic-covariance routines of the former popgraph package: construction of Population Graphs, the neighborhood weights and gravity asymmetry at a chosen bandwidth multiplier, gravity and the source–sink score, directional conditional genetic distance, the source–sink gradient test, the directional isolation-by-graph-distance comparison, and the gravity-field plots and source–sink surfaces used here, together with a generator of design-matched data sets under symmetric migration, and diagnostics of sampling intensity, for calibrating both tests. The package also includes an example data set, gravity, holding one *Redistributed* census from an earlier version of these simulations. The simulation code, analysis scripts and derived data that reproduce every figure and table are available on GitHub and archived on Zenodo (Dyer, 2026b; version 2.0.0; https://doi.org/10.5281/zenodo.24636652). The simulated populations are not stored: each lineage is regenerated exactly from its seed by the archived scripts (Supplemental, S3.1).

### Benefit-sharing

The simulations generated no new samples. The *Araptus attenuatus* genotypes were previously published (Garrick et al., 2013) and are distributed with gstudio as the data set arapat; benefits from this research accrue from the sharing of the software, code and data in public repositories, as described above.

